# A gray eminence in gray matter? Anterior insular connectivity with executive and default mode systems is linked to general intelligence (*g*)

**DOI:** 10.64898/2026.12.29.777293

**Authors:** Oliver J. Bruton, Daniel Kristanto, Christiane M. Thiel, Andrea Hildebrandt

## Abstract

The general factor of mental ability (*g*), which captures shared variance across diverse cognitive tasks, is among the most reliable, heritable and practically useful psychological constructs. Accumulating evidence links higher *g* to stronger anticorrelation between two major functional brain systems: the central executive and default mode networks. Yet the mechanisms underlying this association remain poorly understood. The triple network model attributes the coordination of these systems to the anterior insula (aIns). Here, this framework is leveraged to study intelligence, testing whether the predicted complementary patterns of aIns connectivity are more pronounced in individuals with higher *g*. Using working memory functional magnetic resonance imaging data from the Human Connectome Project (*N* = 753), preregistered and exploratory analyses screen 7,959 insula–cortex connections through regularized structural equation modeling and held-out validation. Connections relevant to *g* predominantly involve the aIns, with minimal posterior insular involvement. Higher *g* is characterized by stronger positive aIns coupling with the intraparietal sulcus and stronger negative coupling with prefrontal and inferior parietal default mode regions. These findings implicate a common control interface serving human intelligence, offering a potential resolution to the apparent tension between functional specialization in the brain and the domain-generality of *g*.

## 1 Introduction

> *“The brain may be regarded (pending further information) as able to switch the bulk of its energy from any one to any other group of neurons; […], accordingly, the amount and the direction of the disposable energy regulate respectively the intensity and the quality of the ensuing mental process”*.
>
> Charles Spearman (1923, p. 346, as cited in Jensen, 1980, p. 236)

Individuals who excel in one cognitive domain tend to excel in others. Charles Spearman (1904) attributed this positive manifold to a general factor of mental ability (*g*). Since then, few psychological variables have been shown to predict scholastic and vocational performance as well as *g* (Haier, 2023). Moreover, *g*’s relevance extends beyond formal academic and professional settings. It shows robust associations with elementary cognitive traits such as perceptual processing speed (Jensen, 2006) and multiple longitudinal studies involving thousands of participants have revealed its link to mortality and morbidity, including inverse associations with adverse health outcomes such as cardiovascular diseases and dementia (Deary, 2010; Deary et al., 2021). More recent examinations of the connection between cognition and mental health suggest that *g* and general psychopathology are *inversely* associated (Xiao et al., 2024). Together, these lines of evidence point to *g* as a trait rooted in core aspects of human physiology, echoing Wechsler’s (1958) proposition that *g* represents a “property of the mind” (p. 124). Correspondingly, *g* is tied to domain-wide executive functions such as attentional control and flexibility, reflecting individual differences in the capacity to integrate and switch between various mental operations (Barbey, 2018; Crano et al., 1972). Despite considerable progress in identifying the neural correlates of *g*, explaining how a domain-general intellectual capacity emerges from the differentiated neural architecture shaped over the course of evolution remains a fundamental challenge for cognitive neuroscience.

In their parieto-frontal integration theory of intelligence (P-FIT), Jung and Haier (2007) identified a generalized brain network linked to *g*, wherein information is processed in a bottom-up fashion, passing through multiple consecutive stages from perception via elaboration to decision-making. Concurrently, Duncan (2010) has inferred the existence of a multiple demand network, activated in response to heightened processing demands irrespective of cognitive domain, which evinces associations with *g* (Duncan, Assem, & Shashidhara, 2020; Woolgar et al., 2018). Moreover, lesion studies demonstrate that the integrity of this network is a *critical* precondition for *g* (Gläscher et al., 2010). Subsequent work has significantly expanded these primary network theories. Inspired by the application of graph theory to neuroimaging data, Barbey (2018) has formulated his network neuroscience theory which aims to explain mental abilities in terms of the dynamic reconfiguration of large-scale brain networks. Crystallized intelligence is associated with easy-to-reach network states reflecting previously acquired knowledge, whereas fluid intelligence involves accessing less readily attainable configurations in response to novel cognitive demands. Within this framework, *g* is assumed to arise from individual differences in the ability to efficiently switch between network states. An important step toward a mechanistic explanation of *g* therefore lies in identifying the neural infrastructure coordinating these transitions and establishing how individual differences in its functional organization relate to intellectual performance. One possibility is that a common regulatory interface governs the selective recruitment of diverse cortical systems, thereby influencing performance across otherwise distinct cognitive domains (Bertolero et al., 2018; Cole et al., 2013; Dosenbach et al., 2006; Ebisch et al., 2013; Wu et al., 2019).

The triple network model of cognitive control (TNM; Menon, 2011) posits precisely such a regulatory mechanism. Central to the TNM is the interplay between the central executive network (CEN), default mode network (DMN) and salience network (SN), which is considered fundamental to cognition (Menon, 2025; Xu et al., 2025). At the heart of this dynamic, the anterior insula (aIns) is thought to engage the CEN involved in attention and working memory, while attenuating activity in the DMN during phases of externally directed cognitive processing (Menon, 2023, 2025). The aIns thus emerges as a candidate neural nexus through which neurocognitive resources are selectively allocated in response to changing task demands (Cai et al., 2016; Ünal et al., 2025). This proposition is supported by the literature, with studies indicating the temporal precedence of the aIns to CEN-DMN decoupling (Menon & Uddin, 2010). Moreover, Cai et al. (2021) identified the aIns as a causal outflow hub, exerting more influence on other brain regions than vice versa, with complementary evidence from neuronal calcium recordings in rodents supporting its inhibitory influence on the DMN (Chao et al., 2023). Interestingly, together with the anterior cingulate cortex (ACC) and middle frontal gyrus (MFG), the aIns has been described as forming the orchestrating core of the multiple demand network particularly sensitive to task difficulty (Assem et al., 2020; Camilleri et al., 2018).

Both the efficient segregation between the CEN and DMN and network properties of the salience network (SN) have been repeatedly associated with *g*, underscoring the insula’s potential as a “switchman” for human intelligence (Basten et al., 2026; Cole et al., 2012; DeSerisy et al., 2021; Hilger et al., 2017b; Santarnecchi et al., 2017; Sripada et al., 2020). Consistent with this account, *g* has been demonstrated to be related to nodal efficiency of the aIns at rest (Hilger et al., 2017a), while task-evoked right aIns activity has been shown to predict IQ and mediate its association with cognitive-control capacity (Wu et al., 2019). Li et al. (2018) had previously investigated the cognitive implications of the fronto-insular cortex in the context of the TNM, linking its directed interplay with the CEN and DMN to executive functioning and memory. Despite this promising evidence, a central conjecture arising from the proposed mechanistic account remains largely untested, namely whether higher *g* is associated with a more pronounced expression of the complementary patterns of aIns connectivity predicted by the TNM. Furthermore, although it is the aIns that is mainly implicated in cognition, with the posterior insula (pIns) relating to predominantly non-cognitive faculties such as interoception, pain perception, and sensorimotor integration (Cai & Menon, 2025; Craig, 2003), the latter has also been sporadically associated with individual differences in cognitive ability (Basten et al., 2015; Tian et al., 2019). This raises the additional question of whether the insula’s association with *g* is primarily attributable to its anterior subdivisions and whether their respective contributions differ along the dorsal-ventral axis (Cai & Menon, 2025; cf. Liang et al., 2025).

The present study aims to address these gaps by analyzing the task-based functional connectivity (FC) between the insula and all major cortical networks to systematically probe its relevance for *g.* Focusing specifically on propositions derived from the TNM, we hypothesize that (1) among the set of insula-to-cortex functional connections most relevant for *g*, aIns-CEN and aIns-DMN edges will occur more frequently than expected based on their proportion among *all* insula-to-cortex connections. Conversely, we do not expect such an enrichment in the case of the pIns (pIns-CEN and pIns-DMN). We further hypothesize that (2) out of all the aIns-to-cortex functional connections emerging as most relevant for *g,* aIns-CEN edges will be predominantly positive across individuals, whereas aIns-DMN edges most relevant to *g* will be predominantly negative. (3) We predict that among the aIns-to-cortex functional connections most relevant to *g*, aIns-CEN edges with positive FC values will also show *positive* correlations with *g*. Conversely, the negative FC values exhibited by those aIns-DMN edges will be reflected in *negative* associations with *g*. A positive association between FC and *g* could reflect either stronger positive coupling or diminished anticorrelation. By establishing the predominant direction of coupling prior to examining its relationship with *g* in an independent sample, it will be possible to differentiate between these possibilities. Lastly, we explore all other insula-to-cortex functional connections deemed relevant for *g*, compare different insula subdivisions and examine graph-theoretical properties to assess whether the aIns exerts its influence on *g* by means of heightened between-network integration.

## 2 Results

### 2.1 Study design and analytical overview

To determine the association between *g* and the insula’s FC profile, we analyzed functional magnetic resonance imaging (fMRI) data acquired during working memory performance (N-back task) in 753 participants from the Human Connectome Project (HCP). Participants were assigned to independent training (*N* = 552) and validation (*N* = 201) samples using a family-aware split (see Experimental Section for details). Latent *g* was derived from nine cognitive tests spanning fluid reasoning (Gf), comprehension-knowledge (Gc), cognitive processing speed (Gs) and short-term memory (Gsm). The insular cortex was subdivided into dorsal and ventral anterior (daIns and vaIns) and posterior (pIns) insula, with the former two jointly constituting the aIns. The CEN and DMN were operationalized as the Control-A and Default-A networks, respectively (Fig. 1).

**Fig. 1.**
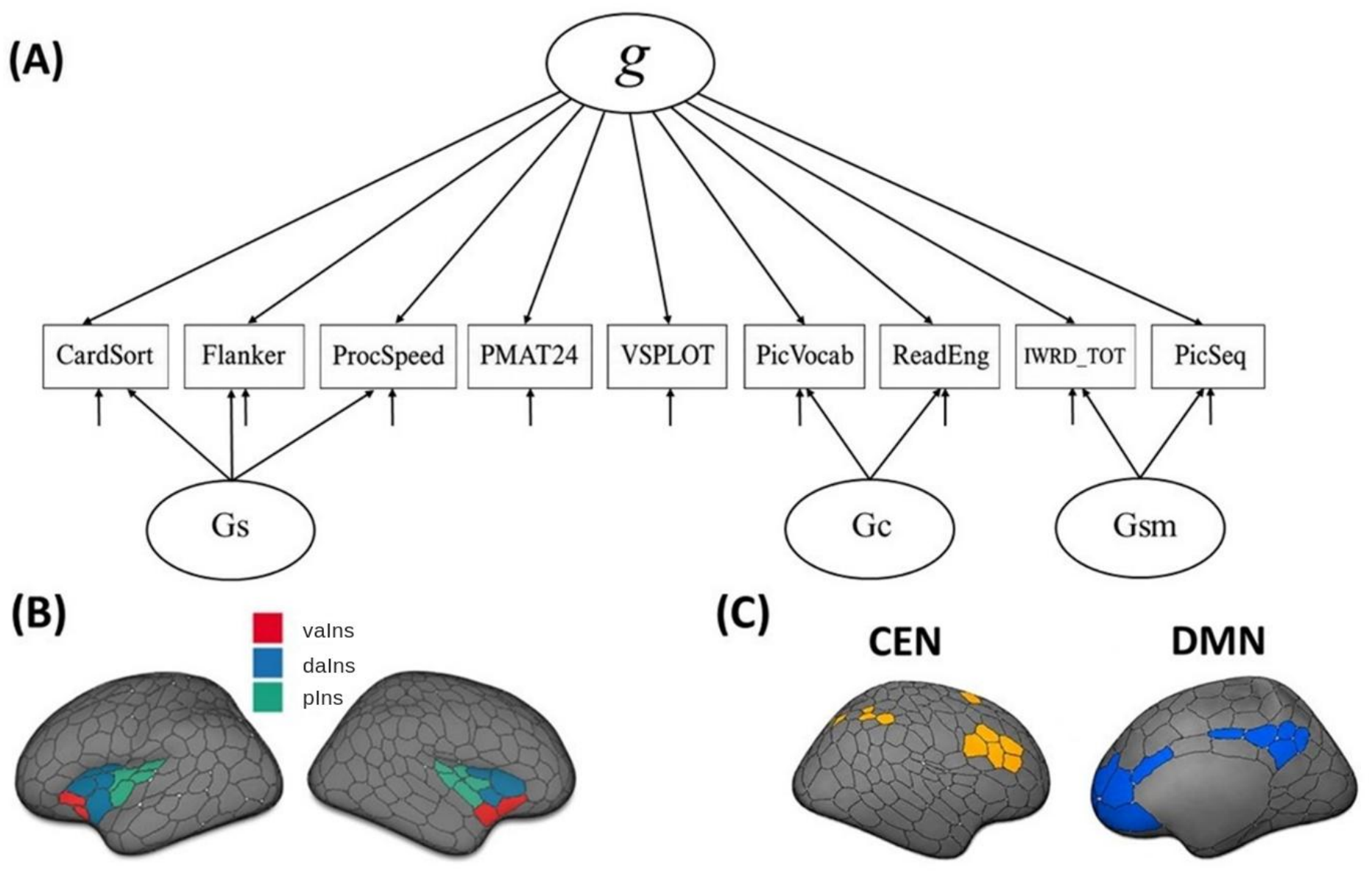
Overview of the measurement model and brain regions of interest. **Panel A.** Measurement model (bifactor confirmatory factor analysis, CFA) used to estimate *g*. Both *g* and the domain-specific (nested) factors are directly linked to the indicators shown in the center. The two subtests tapping fluid reasoning (Gf) PMAT24 and VSPLOT served as reference indicators for identifying *g* (Gs = cognitive processing speed; Gc = comprehension-knowledge; Gsm = short-term memory). **Panel B.** Insula and insular subdivision definitions. The insula was delineated using a multistep procedure and subsequently subdivided into the anterior insula (aIns), in turn consisting of the ventral and dorsal anterior insula (vaIns; daIns), as well as the posterior insula (pIns). **Panel C.** Regions of the central executive network (CEN) and default mode network (DMN). In the present study, the CEN was operationalized as the Control-A network and the DMN as the Default-A network of the Schaefer 400-parcel atlas matched to the Yeo 17-network parcellation. The resulting illustrations were checked against the original R outputs to ensure that the anatomical delineations and network assignments were preserved.

We examined 7,959 functional connections between 21 insular parcels and the remaining cortical parcels. To identify connections most relevant to *g*, we combined feature preselection with bootstrap-based regularized structural equation modeling (regSEM). Two complementary preselection procedures were employed. The preregistered approach prioritized connections exhibiting substantial interindividual variability, quantified by the median absolute deviation (MAD), whereas an additional, non-preregistered connectome-based prediction modeling (CPM) approach prioritized connections exhibiting consistent univariate associations with *g* (Fig. 2).

**Fig. 2.**
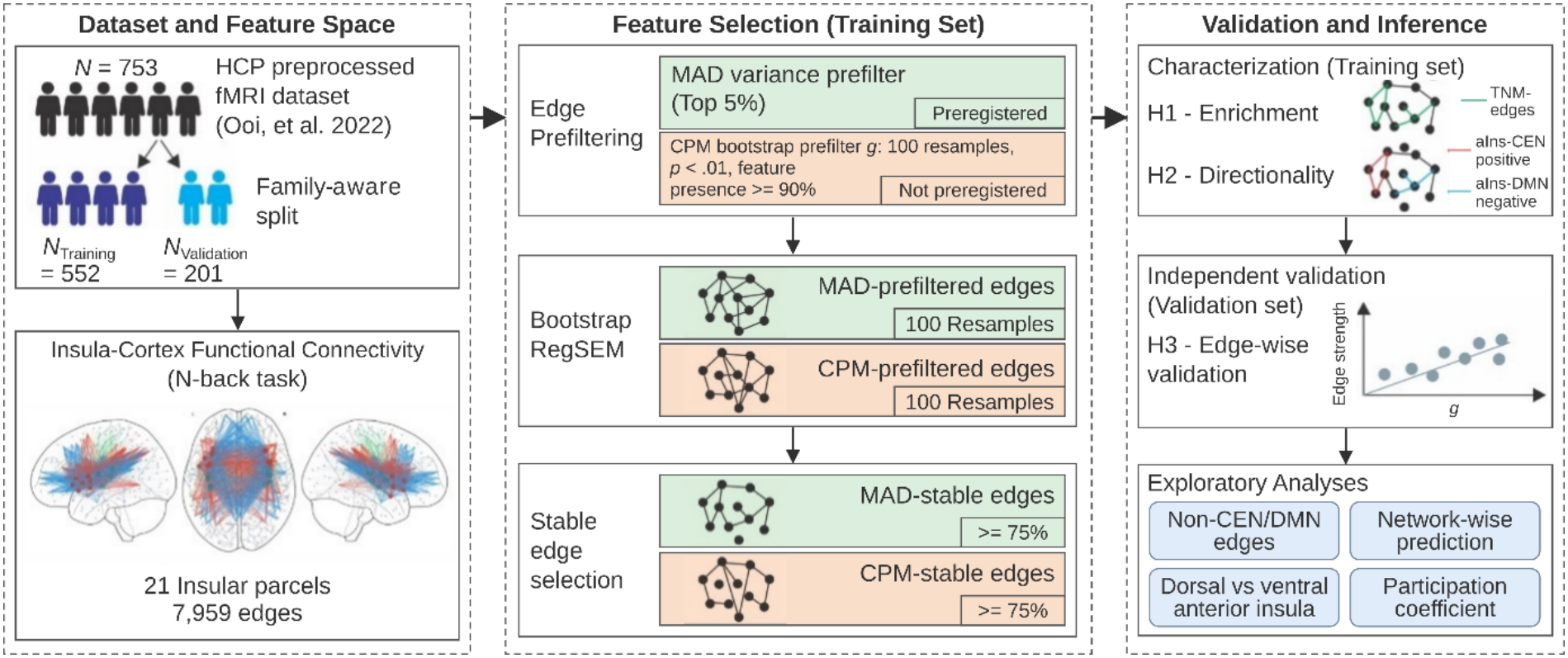
Schematic overview of the analytical framework. HCP participants (*N* = 753) were assigned to training (*N* = 552) and validation (*N* = 201) samples, ensuring that members of the same family remained in the same sample. Insula-to-cortex FC (7,959 edges) was prefiltered using either a preregistered median absolute deviation (MAD) or an exploratory connectome-based prediction modeling (CPM) procedure. Regularized structural equation modeling (regSEM) was subsequently performed across 100 bootstrap resamples, retaining edges with absolute regression coefficients exceeding 10⁻⁶ in at least 75% of successful iterations. Stable edges were tested for TNM-based enrichment (H1) and directionality (H2) in training and independently assessed for associations with *g* in validation (H3). Additional analyses explored non-TNM connections, network-wise prediction, insular subdivisions, and participation coefficients.

In the training sample, we examined whether connections implicated by the TNM were overrepresented among the selected features (H1) and whether their functional coupling exhibited the predicted positive (aIns–CEN) and negative (aIns–DMN) sign directionality (H2). We subsequently tested whether individual differences in these connections were associated with *g* in the hypothesized directions in the independent validation sample (H3). Multiple comparisons were corrected using the Benjamini–Hochberg (BH) procedure.

A bifactor confirmatory factor analysis (CFA) demonstrated acceptable fit in the training and excellent fit in the validation sample. The patterns of factor loadings were largely analogous across samples and, in accordance with previous accounts, measures of Gf and Gc evinced the most substantial *g*-loadings. Multi-group CFA supported strict measurement invariance, indicating that the assessment of *g* was equivalent across training and validation samples (Supplementary Tables S1–S2). MAD- and CPM-based preselection retained 398 and 212 candidate connections, respectively, of which only 46 were shared. Subsequent bootstrap-based regSEM identified 30 stable connections under MAD and 45 under CPM (Supplementary Table S3).

### 2.2 Main analysis: *g* is associated with stronger aIns-CEN and more negative aIns-DMN connectivity

#### Preregistered analysis (MAD)

The MAD-based analysis documented significant enrichment of aIns-CEN connections among the edges most relevant for *g* (3.68-fold enrichment, *p*_BH_ = .044), whereas neither aIns-DMN nor pIns-related edges were significantly enriched. Thus, H1a received partial support, with no evidence of pIns-related enrichment (H1b; Supplementary Table S4). In accordance with the FC directionality predicted by the TNM (H2), positive connectivity predominated across participants for all retained aIns-CEN connections and negative connectivity for all retained aIns-DMN connections. These patterns remained significant after correction for multiple comparisons, both in terms of sign prevalence and FC magnitude (Fig. 3; Supplementary Table S5). Three of four aIns-CEN and two of three aIns-DMN connections were significantly associated with *g* after BH-correction in the validation sample. Higher *g* was associated with stronger positive connectivity between the right daIns and right intraparietal sulcus (IPS; *ρ* = .152–.234), as well as stronger negative connectivity between the right daIns and left inferior parietal and dorsal prefrontal DMN regions (*ρ* = −.199 to −.158; Supplementary Table S6).

**Fig. 3.**
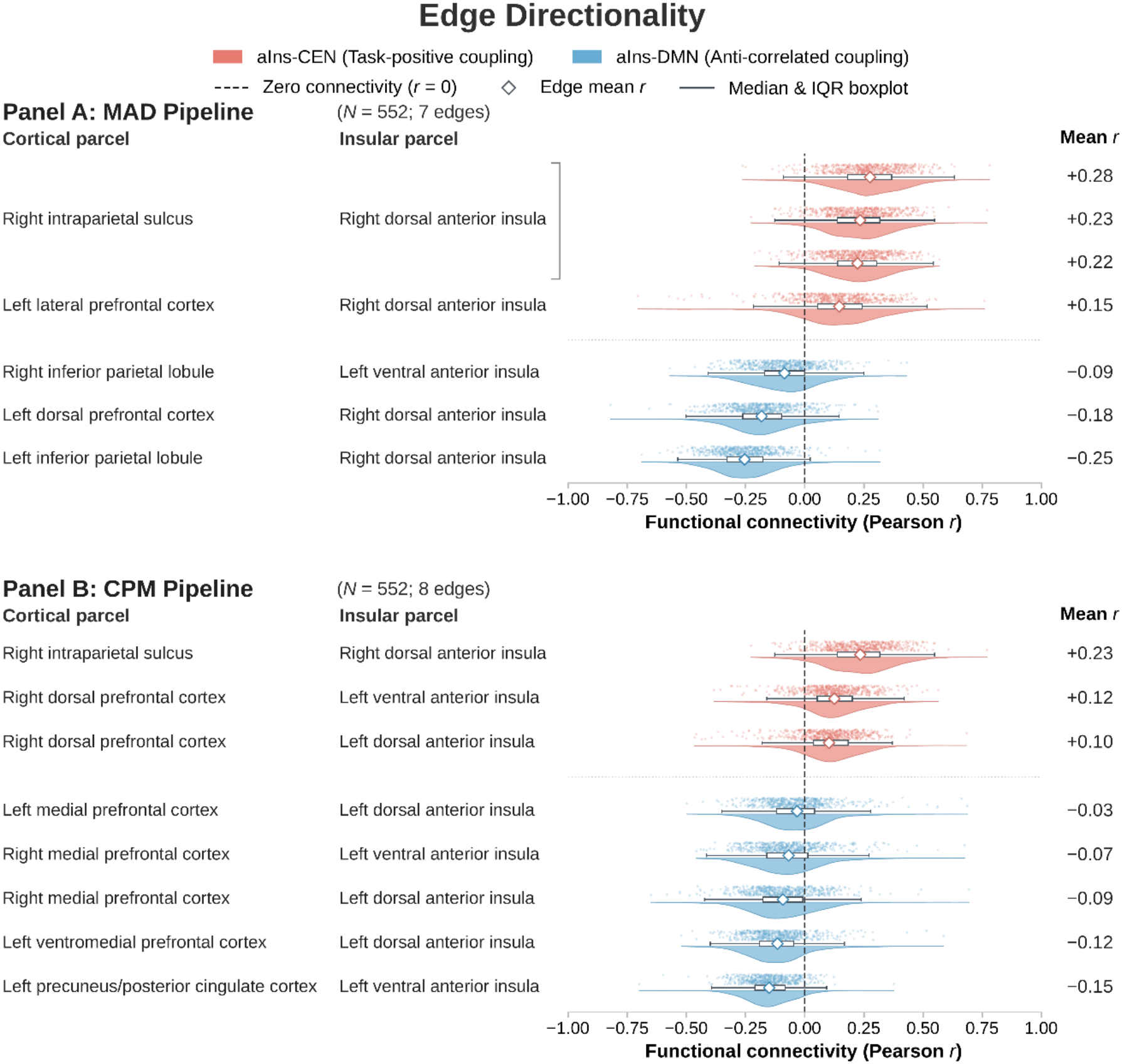
FC profiles of TNM-connections associated with *g.* Individual FC values for the aIns-CEN and aIns-DMN edges retained by the MAD- and CPM-based analyses in the training sample (*N* = 552). FC is expressed as Pearson correlations. Points represent individual participants, with edge-specific distributions and mean *r* values shown for each retained connection. Positive values indicate positive functional coupling and negative values indicate negative functional coupling. Across both feature-selection approaches, retained aIns-CEN connections showed predominantly positive connectivity, whereas retained aIns-DMN connections showed predominantly negative connectivity.

#### Non-preregistered analysis (CPM)

Both aIns-CEN and aIns-DMN connections were descriptively overrepresented, yet neither effect achieved statistical significance (H1a). As under MAD, no significant enrichment of pIns-related edges was observed (H1b; Supplementary Table S4). All retained aIns-CEN and aIns-DMN connections exhibited significant TNM-consistent FC directionality, both in terms of sign prevalence and FC magnitude (H2; Supplementary Table S5). The validation analysis (H3) yielded convergent evidence, identifying significant associations between *g* and right daIns-IPS (*ρ* = .213) as well as left daIns-ventromedial prefrontal connectivity (*ρ* = −.158). Although fewer associations survived correction under the CPM-based approach, all retained aIns-CEN and aIns-DMN connections in both analyses were associated with *g* in the hypothesized direction (Supplementary Table S6). Notably, one right daIns-IPS connection emerged as significantly associated with *g under both analytical approaches* (Fig. 4).

**Fig. 4.**
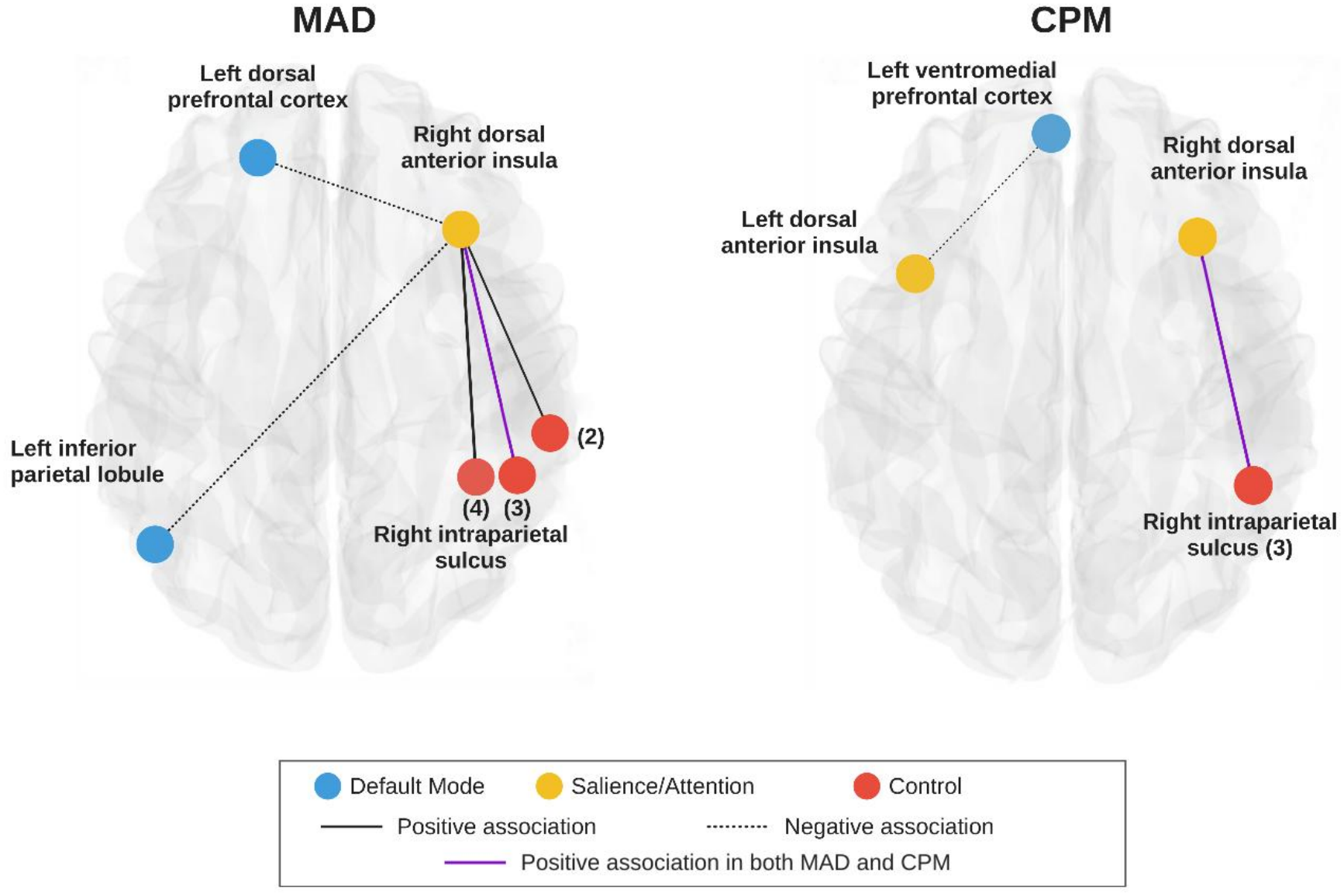
Insula-to-network edges identified as most relevant for *g*. Insula-to-cortex edges identified following MAD-based feature selection (preregistered) and CPM (not preregistered). For each analytical approach, an axial view is depicted. Nodes indicate cortical parcels participating in the identified connections and are colored according to their large-scale functional network assignment: DMN (blue), SN (yellow), and CEN (red). Solid lines indicate positive associations with *g*, whereas dotted lines denote negative associations with *g*. The connection between the right dorsal anterior insula and right intraparietal sulcus (3), identified by both analytical approaches, is highlighted in purple. Line thickness is proportional to the absolute correlation magnitude, with thicker lines signifying stronger associations. Node size is increased for visualization and does not represent effect magnitude.

#### 2.3 Exploratory analysis: *g*-related insular connectivity extends beyond the TNM’s core

##### Preregistered analysis (MAD)

Seven of the 23 edges identified in the exploratory approach survived BH correction, primarily involving control, dorsal-attention (DAN) and salience/ventral attention (SN/VAN) networks. Across the main and exploratory analyses combined, 15 of the 16 retained control and default connections exhibited the predicted positive and negative associations with *g*, respectively, extending the TNM-consistent directional pattern to several non-canonical subnetworks (Supplementary Table S7). While daIns connections were more frequently identified, vaIns connections exhibited significantly larger absolute correlations with *g* (*p* = .014) and were more likely to survive BH correction (*p* = .023). No pIns-related edges identified in the exploratory analysis survived BH correction (Supplementary Table S8). Network-specific ridge regression analyses indicated that insula-Control-C connectivity exhibited the strongest out-of-sample predictive performance (*r* = .301, *R*² = .061). Connectivity with DAN-B and several other control and default subnetwork divisions also demonstrated comparatively strong predictive performance (Supplementary Table S9).

##### Non-preregistered analysis (CPM)

Fifteen of the 35 edges identified in the exploratory analysis survived BH correction, predominantly involving control and dorsal attention subnetworks, with additional connections involving default, somatomotor and limbic subnetworks. The TNM-consistent directional pattern observed under MAD selection was partially corroborated, with the Control-B subnetwork representing a notable exception (Supplementary Table S7). Although vaIns connections again exhibited descriptively larger absolute correlations with *g*, neither the difference in correlation magnitude nor the difference in the likelihood of surviving BH correction reached statistical significance. Only one pIns-related edge survived BH correction (Supplementary Table S8). As was the case with MAD, insula-Control-C connectivity exhibited the strongest out-of-sample predictive performance (*r* = .302, *R*² = .087), with connectivity involving DAN-B and other control and default network subdivisions also figuring prominently (Supplementary Table S9).

#### 2.4 Insular participation coefficient is negatively associated with *g*

To examine whether higher *g* is linked to greater network integration of the insula, we computed the weighted participation coefficient (PC), a measure quantifying how evenly a region’s connectivity is distributed across networks. Across the six graph-density thresholds examined, insular PC values were predominantly negatively associated with *g*. Of the 126 parcel-density associations examined, 90.5% were negative, with 18 surviving BH correction. The most consistent associations involved a left daIns parcel and a right pIns parcel, indicating that the negative relationship between PC and *g* was not confined to the aIns (Supplementary Table S10). Decomposition of insular connectivity across Yeo-17 networks revealed a differentiated pattern: proportional connectivity with Control-A was predominantly positively associated with *g*, whereas associations with default and limbic network subdivisions were predominantly negative. Analyses of absolute connectivity strength corroborated the negative associations with default and limbic systems, although the positive association with Control-A was attenuated (Supplementary Tables S11–S12). Finally, we examined signed connectivity differences between the anterior and posterior insula (aIns minus pIns) across the full connectome, without edge selection or graph thresholding. Higher *g* was associated with a more positive connectivity difference for Control-C (*ρ* = .262, *p*_BH_ = .001) and a more negative difference for Default-B (*ρ* = −.202, *p*_BH_ = .013; Supplementary Table S13).

### 3 Discussion

While the aIns has been widely implicated in the coordination of cognitive processes across domains, the present study provides, to our knowledge, the first systematic evidence linking individual differences in the expected connectivity patterns given such a coordinating role to *g*. Across both analytical approaches, all retained aIns-CEN and aIns-DMN connections exhibited associations with *g* in the anticipated directions, with significant associations emerging for both pathways in the validation sample. This offers a novel mechanistic account of the neurobiological basis of *g* by lending credence to the view that the aIns may not only serve as a bottleneck of cognitive control (Wu et al., 2019) but as a bottleneck of *g* more globally. The predominance of *g*-relevant edges incorporating the aIns is particularly informative in this regard. Unlike the pIns, the aIns participates in the transmodal integration of information, contributing to the deployment of domain-invariant cognitive resources in response to changing task demands (Molnar-Szakacs & Uddin, 2022; Pan et al., 2025). Its relevance for *g* may therefore derive in part from its capacity to modulate the engagement of cortical regions whose contributions to various cognitive operations differ markedly. The exploratory analyses further bolstered this interpretation, revealing that the aIns-to-cortex connections most relevant for *g* mainly involve several multimodal association systems previously implicated in intellectual functioning, such as attention, control and default mode networks (Chopra et al., 2024; Jung & Haier, 2007). Conversely, edges involving unimodal sensory and limbic networks were largely absent among the most meaningful *g*-connections.

Despite limited evidence for enrichment, the observed associations with *g* exhibited considerable anatomical specificity. The link between *g* and the functional coupling between the aIns and parcels located in the *parietal association cortex*, specifically the IPS, merits particular attention in this respect. Following the regSEMs based on the MAD prefilter, all significant CEN edges consisted of aIns-IPS connections. Moreover, despite minimal overlap between the edge pools identified by the MAD and CPM prefilters, one *g*-relevant aIns-IPS edge emerged from both pipelines as significant, underscoring the robustness of this association to different feature-selection strategies (see Fig. 4). The parietal lobe’s importance is undergirded by the outcome of the exploratory analyses, revealing that four non-TNM edges involved parietal parcels (seven out of 15 for the CPM-based edge pool), the majority of which were positive.

These effects coincide with accounts of the IPS’s connectivity, showing that its anterior subregion hIPS1 is both structurally and functionally connected to the insula (Uddin et al., 2010). Furthermore, the behavioral relevance of this linkage is illustrated by a large meta-analysis by Rottschy et al. (2012), who identified a network underlying working memory, an ability often regarded as extremely close to *g* (Wilhelm, Hildebrandt, & Oberauer, 2013). This network was composed of a small number of regions encompassing the aIns bilaterally and the IPS, including hIPS1. More recently, another meta-analysis on the domain-specific and -general functional correlates of reading and mathematics in children and adults documented that the bilateral aIns was among a small set of cortical regions activated across both domains in all age groups (Ünal et al., 2025). Matching its affiliation with the multiple demand network, greater aIns activation was observed in task settings of higher complexity. Most importantly, the right aIns and the IPS were coactivated in mathematics in both age groups, reflecting the well-established role of the IPS in quantitative information processing (Karami et al., 2025), one of the most *g*-loaded neurocognitive functions (Keith & Witta, 1997). In conjunction with the insight that superior *g* is closely tied to parietal activation levels (Lee et al., 2006), this suggests that heightened insulo-parietal coupling during conscious mental manipulation may be a pivotal characteristic of *g*.

In contrast, none of the retained connections between the aIns and frontal compartments of the CEN exhibited significant associations with *g.* This finding was surprising, given that both control and attention networks occupy a sizable portion of the lateral prefrontal cortex, traditionally identified as a key neurological constituent of *g* (Duncan et al., 1996). Despite its prominence in the TNM, there was no significant *g*-related connection between the aIns and ACC, frequently invoked as forming the core SN axis of CEN-DMN switching and saliency processing (Menon & Uddin, 2010). Though puzzling at first glance, these findings may be considered in light of the neural efficiency hypothesis of *g*, broadly stating that *g* is associated with an optimized deployment of neuronal resources (Neubauer & Fink, 2009). In keeping with this presumption, individuals evincing elevated *g*-levels have been shown to exhibit less neuronal activity in tasks of medium complexity as compared to individuals lower in *g*. This economization effect is most typically observed in prefrontal regions linked to metabolically costly processing (Neubauer & Fink, 2009). Conceivably, the demands imposed by the N-back paradigm permitted individuals of higher *g* to perform the requisite mental operations with comparatively limited recruitment of frontal executive resources. Under such conditions, individual differences in *g* might be more readily discernible in the functional engagement of regions directly involved in the manipulation of task-relevant information (cf. Li et al., 2025).

Additionally, our observation that *lower* PC values across the insula were significantly associated with higher levels of *g* points toward a potential *network-level manifestation* of neural efficiency (Schultz & Cole, 2016). As the PC quantifies the extent to which a region’s connections are distributed across different functional networks, lower values may reflect greater connectional specialization, with connectivity concentrated within a smaller number of networks rather than diffusely distributed across the brain (Baum et al., 2017; Bertolero et al., 2017; Guimerà & Amaral, 2005). While contrasting with previously reported positive associations between insular PC and *g* at rest (Hilger et al., 2017b), this interpretation converges with recent findings studying *g* in the context of brain network topology. Dong et al. (2024), for instance, linked higher IQ to reduced degree centrality of the VAN, prominently involving the aIns and ACC, whereas Neudorf, Shen, and McIntosh (2024) found higher Gf to be associated with lower structural nodal efficiency of the bilateral insula and lateral prefrontal cortex. Given that the *g*-related aIns connections discovered here predominantly involved higher-order association systems, the negative PC–*g* correlations may reflect preferential integration with these networks.

Turning to DMN-related connections, the MAD-based pipeline yielded an edge terminating in the inferior parietal/angular gyrus region ranking among the most consistently identified locations of control-default and cross-control hubs, as well as another edge targeting a superior/middle frontal region likewise implicated as a connector hub (Demeter et al., 2023; Gordon et al., 2018). Beyond this, the single CPM-derived aIns-DMN connection surviving correction provides an intriguing convergence with Santarnecchi et al. (2017), who found that a meta-analytically derived Gf network, encompassing the aIns, showed negative resting-state coupling with an inferior-medial prefrontal region of the DMN closely corresponding to the territory targeted by the aIns-DMN edge identified here. The observation that this inverse relationship is more pronounced in individuals higher in *g* is compatible with the discussed involvement of the aIns in disengaging the DMN in response to externally imposed task demands (Sridharan et al., 2008; Menon & Uddin, 2010). In line with this reasoning, higher functional connectivity values between the DMN and VAN have been implicated in the prediction of lower fluid intelligence across adulthood (Jiang et al., 2022). Considered in combination, our findings motivate the question of whether the apparent role of the aIns in CEN-DMN orchestration and *g* may share a distinct microstructural basis. Menon and Uddin (2010) suggest that a morphologically distinctive neuron type, the von Economo neuron (VEN), may represent a specific biological correlate of network switching. Their large size, paired with sparse dendritic branching, suggests that VENs may be particularly well suited to rapidly transmit information across large cortical distances (Banovac et al., 2025; Bruton, 2021; Fuentealba-Villarroel et al., 2022; Liu et al., 2026). This view tallies with the *g*-neuron theory put forward by Bruton (2021), according to which functionally specialized neuron types such as VENs may explain part of the variance in *g*. Interestingly, despite the numerical predominance of daIns connections, the vaIns, known to contain the highest concentration of VENs, exhibited descriptively stronger absolute associations with *g* in both pipelines, although this difference attained statistical significance only under MAD-based selection. Whether regional disparities in neuronal composition contribute to the observed functional differentiation of the insula constitutes an intriguing avenue for future research.

#### Limitations

The reliance on measures of static FC precludes the inferences necessary to establish definitive directional links. However, converging evidence from methods capable of resolving directed interactions, including effective connectivity analyses and direct cortical stimulation, supports a driving influence of the aIns on other cortical regions (Cai et al., 2016, 2021; Dionisio et al., 2019; Goulden et al., 2014; Pinheiro et al., 2026; Sridharan et al., 2008), providing compelling support for our interpretations. Nevertheless, to establish that *g* in fact depends on effects exerted by the aIns, a next step should consist in expanding the approach by directionally interpretable methods such as dynamic causal modeling (DCM). Another limitation concerns the employed fMRI task, as the observed connectivity pattern may partly reflect processes particularly salient to the N-back paradigm, necessitating replication across different cognitive domains. As FC was estimated across the entirety of the paradigm without prior regression of task-evoked responses, a potential influence of shared task-related activation on the current results cannot be ruled out (Cole et al., 2019). However, prior work has shown that task-based FC contains information related to *g* beyond task-evoked activation (Greene et al., 2020) and that retaining task-evoked responses may enhance the reliability and behavioral predictive utility of FC estimates (Zhao et al., 2023; Rai et al., 2024). Notwithstanding this, future studies should attempt to estimate the relative contribution of task-evoked responses to the type of associations documented here. Furthermore, given the potential influence of global signal regression on the magnitude and prevalence of negative functional correlations (Murphy et al., 2009), the robustness of the observed aIns-DMN connectivity patterns to alternative preprocessing strategies warrants investigation. Finally, the anatomical focus on the insula leaves its relative contribution to individual differences in *g* compared with other regions implicated in cognitive control to be established.

### 4 Conclusion

The present findings suggest that the relevance of the aIns to *g* derives in part from a fundamental requirement shared by diverse cognitive operations: the selective recruitment of distributed neural resources. The widespread involvement of the aIns across cognitive domains may thus reflect its strategic position upstream of the computations underlying individual mental abilities. Variation in the efficiency of such an interface would have consequences across multiple cognitive domains, thereby contributing to the variance shared among them. Crucially, this account assigns equal conceptual importance to the recruitment of task-positive systems and the disengagement of potentially interfering processes (cf. He et al., 2025; Riddle et al., 2020). Within the working memory paradigm utilized in the present study, this principle is exemplified by the prominent coupling of the aIns with the intraparietal sulcus, a region supporting functions specifically implicated in the task such as attentional control, information integration, and serial-order processing (Boeken & Markett, 2023; Cristoforetti et al., 2022; Killebrew, Mruczek, & Berryhill, 2015; Regenbogen et al., 2018). More generally, the specific connectivity profile of the aIns should vary according to the task being performed, while the efficiency of these interactions should consistently relate to individual differences in *g* across domains (cf. Ebisch et al., 2013; Popp et al., 2025). Building on the present findings, methods permitting direct assessment of neuronal activity could help resolve the temporal dynamics of the regulatory processes attributed to the aIns (e.g., Huang et al., 2025). Determining whether this regulatory mechanism generalizes across cognitive domains and can be traced to neuronal dynamics would, in turn, facilitate the identification of its microstructural underpinnings. More than a century after Spearman first described *g*, the search for its biological origins may ultimately bring us back to his conception of “mental energy” and the mechanisms governing its allocation.

### 5 Experimental Section

#### 5.1 Preregistration

Hypotheses and analysis methods were preregistered in a study protocol, on the Open Science Framework (OSF; https://osf.io/pm92z). Large parts of this section are identical to the preregistered protocol. The rationale and details pertaining to a deviation from the preregistration involving an alternative prefilter strategy are described in section 5.4.

#### 5.2 Dataset and assessment procedures

##### Dataset and participants

All data included are derived from the large-scale open-access dataset of the WU-Minn Young Adult Human Connectome Project (HCP; https://www.humanconnectome.org/). More specifically, we drew on preprocessed FC matrices along with cognitive test scores from a larger HCP-subsample (Ooi et al., 2022). The use of previously processed fMRI data was motivated by the aim of enhancing comparability across studies, as preprocessing and analytical decisions have been shown to increase variability in neuroimaging results (Botvinik-Nezer et al., 2020). In addition, preprocessing large neuroimaging datasets involves substantial computational and energy costs (Souter et al., 2023, 2024). Inclusion and exclusion criteria correspond to those applied in the source studies (cf. cited references).

The present study constitutes a secondary analysis of de-identified HCP data. The original HCP study was approved by the Institutional Review Board of Washington University in St. Louis, and all participants provided written informed consent. Data were accessed and analyzed in accordance with the applicable HCP Data Use Terms. Participants had been preselected in an earlier study on the basis of robust quality control (e.g., motion censoring; cf. Li et al., 2019; *N* = 953). From this selection, participants with complete psychometric and neuroimaging data were retained (*N* = 753; age range = 22–37; mean age: 28.6; ♂ = 46.88%/♀ = 53.12%; Li et al., 2019; Ooi et al., 2022). We constructed a training (*N* = 552) and validation subsample (*N* = 201) divided such that members of the same family were allotted to the same subsample in an effort to prevent family leakage (Li et al., 2019; Sabuncu et al., 2016; family-aware split). Moreover, the size of our validation set was chosen in accordance with DeYoung et al. (2025), who recommend a sample size of at least *N* = 200 to detect effect sizes of approximately *r =* .20 in brain-behavior association analyses.

##### Task fMRI paradigm

To assess the insula’s FC profile during mentally demanding processing, we utilized task-based fMRI data captured during working memory performance. In the HCP, working memory is operationalized by means of the N-back task, which involves the sequential presentation of images from four stimulus categories (Barch et al., 2013). Participants were instructed to respond whenever an image matched either the image shown at the beginning of the block (0-back condition) or the image presented two trials earlier (2-back condition). Each of the two runs consisted of eight task blocks (four per condition; 10 trials per block, 2.5 seconds per trial) and four fixation blocks lasting 15 seconds each (Barch et al., 2013).

##### fMRI data acquisition and preprocessing

Acquisition parameters and preprocessing pipelines are described in Van Essen et al. (2013), Glasser et al. (2013) and, specifically for the FC matrices employed here, Ooi et al. (2022). Imaging data were acquired using a 32-channel head coil on a 3T Siemens Skyra scanner (TR = 720 ms, TE = 33.1 ms, 72 slices, 2 mm isotropic voxels, multiband acceleration factor = 8; right-to-left and left-to-right phase-encoding directions). In keeping with their previous analyses, Ooi et al. (2022) applied motion censoring and global signal regression (GSR; Li et al., 2019; He et al., 2020; Kong et al., 2021). Frames with FD > 0.2 mm or DVARS > 75 were censored, along with the immediately preceding and two subsequent frames. Segments comprising fewer than five consecutive uncensored frames were likewise censored.

##### Psychometric measures

*g* was estimated based on multiple cognitive tests as part of the NIH Toolbox, as well as additional subtests taken from the Penn Computerized Neurobehavioural Battery (Akshoomoff et al., 2013; Penn Computerized Neurobehavioral Battery, n.d.). Building on previous studies that have analyzed HCP data, we assumed a structure of cognitive abilities grounded in the Cattell-Horn-Carroll (CHC) Model (Carroll, 1993; Dubois et al., 2018; Kristanto et al., 2023). The utilized tests tap into four separate stratum II abilities as defined by the CHC (McGrew, 2009, 2023): fluid reasoning (Gf; forming the reference domain for *g*), comprehension-knowledge (Gc), short-term memory (Gsm) and cognitive processing speed (Gs). This facilitated the adequate measurement of a psychometrically and psychologically sound *g*-factor (Fig. 1, Panel A; Jensen & Weng, 1994).

#### 5.3 Data analytic procedure

All statistical analyses were carried out using the R Software for Statistical Computing (version 4.4.0, R Core Team, 2024) and all stochastic procedures, including family-aware splitting and bootstrap resampling, were controlled using a fixed global master seed with deterministic offsets to ensure full reproducibility.

##### 5.3.1 Feature space description

###### Functional connectivity (FC) estimation

The precomputed FC matrices consisted of ROI-by-ROI Pearson correlation coefficients computed between the mean time series of all cortical parcels defined by the Schaefer-400 atlas (Schaefer et al., 2018), matched to the Yeo et al. (2011) 17-network parcellation. FC was estimated separately for each run across the entirety of the N-back paradigm, including both load conditions and all stimulus categories, without prior regression of task-evoked responses or bandpass filtering. Censored frames were excluded from correlation calculations (L. Q. R. Ooi, personal communication, December 15, 2026). For the present analyses, the supplied correlation coefficients were Fisher *z*-transformed. For descriptive reporting, individual FC values were back-transformed to Pearson *r*, while edge-specific mean correlations were obtained by averaging across participants on the Fisher *z*-scale prior to back-transformation. For each participant, the vectorized lower triangle of the resulting 400 × 400 matrix comprised 79,800 unique ROI-to-ROI edges. The feature universe comprised all insula-to-cortex edges within this connectome, including both ipsilateral and contralateral connections. Insula-insula connections were excluded. Each retained edge was assigned to one of the 17 networks as identified by its non-insular parcel, resulting in 17 insula-to-network feature sets.

###### Regions and networks of interest

To represent the networks included in the TNM anatomically, we operationalized the CEN and DMN as the Control-A and Default-A networks, respectively (Menon & Uddin, 2010; Uddin, 2016). To delineate the insula and its established subdivisions (vaIns, daIns and pIns; Deen et al., 2011), we applied a three-step procedure comprising name-based selection, proximity-based selection and assignment, and an anatomical atlas cross-check. This resulted in a final set of 21 insular parcels (Fig. 1, Panel B; see Supplementary Methods for details).

##### Estimation of latent g

*g* was estimated by means of a bifactor model. In classical bifactor models, all latent variables are orthogonal, and every indicator loads onto a *g*-factor in addition to a domain-specific nested factor (Dubois et al., 2018; Gignac & Watkins, 2013; Bruton, 2024). Bifactor models have already been applied to the HCP data, yielding good fit as shown by Dubois et al. (2018). Specifically, we implemented a bifactor-(S–1) specification (Eid et al., 2017), which represents a formal variant of the classical bifactor model and is designed to improve model stability and interpretability. It uses one cognitive domain as a reference for *g*. We chose fluid intelligence as our reference domain, as it is widely considered the best marker for *g* (Caemmerer et al., 2020). The indicator variables of the reference domain do not evince loadings on any nested factor (Eid et al., 2017). During training-set feature selection, the measurement model was embedded within a structural model in which *g* was regressed on insula-to-cortex FC predictors. The domain-specific factors were included to account for domain-specific variance beyond *g*. Our main analysis was limited to *g*.

#### 5.3.2 Feature selection (training set)

##### Prefilter

To retain FC edges with the highest between-subject variability, we applied a prefilter based on median absolute deviation (MAD; Xia et al., 2018). The top 5% of edges in the training sample were retained as candidate predictors and grouped by target network (cf. Pan et al., 2024; Wang et al., 2020).

##### Regularized structural equation modeling (regSEM)

Within each target network, we estimated a structural equation model (SEM) consisting of the preregistered bifactor measurement model and a structural regression of latent *g* onto the corresponding MAD-prefiltered edges. Elastic net regularization (α = .50; Jacobucci et al., 2019; Li et al., 2021; Marek et al., 2026), with lambda selection based on the Bayesian Information Criterion (BIC) was employed. To warrant robustness of selected predictors, regSEM was embedded within a bootstrap stability framework comprising 100 resamples from the training set. Edges with absolute regression coefficients exceeding 10⁻⁶ in at least 75% of successful bootstrap iterations were retained for hypothesis testing (Werner, 2023; see Supplementary Methods for details).

#### 5.3.3 Theory-driven characterization (training set)

To characterize the selected *g*-relevant features with respect to key assumptions derived from the TNM (H1a, H1b, and H2), we used the same participant data as for feature selection (training set). Although this approach limits the inferential strength of these analyses due to the risk of circularity (double-dipping), it preserves an independent validation set of sufficient size for testing our main confirmatory hypothesis (H3). To evaluate whether selected edges were disproportionately drawn from hypothesized insula-to-network categories, *enrichment analyses* were conducted using one-sided Fisher’s exact tests (hypergeometric formulation). The reference universe consisted of all insula-to-cortex edges with a defined target network. Enrichment was tested for aIns-CEN and aIns-DMN edges (H1a), with pIns-CEN and pIns-DMN edges examined as comparison categories (H1b). False discovery rate was controlled using the Benjamini-Hochberg procedure (*p*_BH_; Benjamini & Hochberg, 1995). *Directional consistency* of selected edges was also evaluated in the training set. For bootstrap-stable aIns-CEN and aIns-DMN edges, we examined whether edge strengths conformed to predicted directions (positive for aIns-CEN; negative for aIns-DMN). For each edge, a one-sided binomial test was performed to assess whether the proportion of individuals exhibiting the predicted sign exceeded 0.5. In addition, one-sided one-sample *t*-tests (or Wilcoxon signed-rank tests when normality assumptions were violated) were applied to Fisher *z*-transformed FC values to assess whether edge strengths differed from zero in the predicted direction. *p*-values were corrected using the BH procedure within each category, separately for sign prevalence and FC magnitude.

#### 5.3.4 Independent confirmatory analysis (validation set)

The goal was to determine whether edges selected by regSEM and exhibiting TNM-consistent directionality in the training set were associated with *g* in the expected direction in the independent subsample. Importantly, validation-set latent *g* scores were estimated exclusively from the cognitive measurement model, without inclusion of FC predictors, thereby ensuring independence of the criterion from the FC features subsequently tested. Spearman correlations were then computed between each retained aIns-CEN and aIns-DMN edge and validation-set *g*. *p*-values were converted to one-sided tests consistent with the directional hypotheses and BH corrected.

#### 5.3.5 Exploratory analysis

##### Exploratory analyses

We examined associations between non-TNM insula-to-cortex edges and *g*, differences in the magnitude and prevalence of significant associations between daIns and vaIns, and network-specific predictive utility using ridge regression. To examine the integrative properties of the insula, weighted participation coefficients (PC; Gordon et al., 2018; Khundrakpam et al., 2017) were computed across six graph densities and correlated with *g*. To further characterize the PC-*g* pattern, we examined associations of proportional and absolute network-specific connectivity strength with *g*, as well as signed aIns-pIns connectivity contrasts (see Supplementary Methods for details).

### 5.4 Non-preregistered analysis extensions

Following application of the MAD prefilter, a preliminary inspection of univariate edge associations with *g* in the training sample revealed that many potentially relevant edges had been excluded. Thus, to avoid prefilter-associated distortions of any obtained results, we decided to repeat the entire analysis using an alternative feature preselection method. For this purpose, we resorted to connectome-based prediction modeling (CPM), which selects edges based on univariate correlations with the target behavioral variable. More precisely, we adapted an approach utilized by Wei et al. (2020), who combined CPM with bootstrapping to further increase the signal-to-noise ratio and thus robustness. We implemented bootstrap resampling with replacement within the training set defined by the family-aware split. In each bootstrap resample (NB = 100; resample size = 552), we computed Spearman correlations between each insula-cortex edge and training-set latent *g* and retained edges meeting *p* < .01. Feature prevalence (FP) was defined as the proportion of bootstraps in which an edge met this criterion, and edges with FP ≥ 0.90 were retained for downstream regSEM. All hypothesis tests and feature-selection-dependent exploratory analyses were repeated using the CPM-prefiltered pipeline, whereas whole-connectome analyses, including the PC analysis, were independent of feature preselection.

## Declaration of AI-Assisted Technologies

During manuscript preparation, the authors used ChatGPT (OpenAI) to assist with language and code editing and the preparation and refinement of scientific illustrations and data visualizations. All resulting content was reviewed and verified by the authors against the original data and analytical outputs. The authors take full responsibility for the final manuscript.

## Data Availability Statement

The data underlying this study are available through the HCP data repository (https://www.humanconnectome.org/) subject to the applicable data access and use agreements. Preprocessed FC data were obtained from Ooi et al. (2022) and are available at https://github.com/ThomasYeoLab/Ooi2022_MMP_HCP. The preregistered study protocol is available on the Open Science Framework (https://osf.io/pm92z).

## Acknowledgments

This research has been partially funded by the Deutsche Forschungsgemeinschaft (DFG, German Research Foundation) under Germany’s Excellence Strategy – EXC 2177/1 - Project ID 390895286. Data were provided by the Human Connectome Project, WU-Minn Consortium (Principal Investigators: David Van Essen and Kamil Ugurbil; 1U54MH091657) funded by the 16 NIH Institutes and Centers that support the NIH Blueprint for Neuroscience Research; and by the McDonnell Center for Systems Neuroscience at Washington University.

