## Supplementary Materials for "A gray eminence in gray matter? Anterior insular connectivity with executive and default mode systems is linked to general intelligence (*g*)"

**[b]Biological Psychology, Department of Psychology, Carl von Ossietzky Universität Oldenburg, Oldenburg 26129, Germany**

**[c]Research Center Neurosensory Science, Carl von Ossietzky Universität Oldenburg, Germany**

**[d]Cluster of Excellence “Hearing4All”, Carl von Ossietzky Universität Oldenburg, Germany**

[*]**oliver.bruton@uni-oldenburg.de**

**daniel.kristanto@uni-oldenburg.de**

**christiane.thiel@uni-oldenburg.de**

[*]**andrea.hildebrandt@uni-oldenburg.de**

* Corresponding authors


##### Insular cortex selection procedure

We applied a three-step procedure to delineate the insular lobe, as well as its established subdivisions (Deen et al., 2011).

1. **Name-based selection**: We selected all parcels whose label names directly classify them as insular (token “Ins” or “Insula”).
2. **Proximity-based selection and assignment:** For each remaining parcel, we calculated the Euclidean distance from its MNI coordinates to the centroids of the ventral and dorsal anterior insula (vaIns and daIns) and the posterior insula (pIns) identified by Deen et al. (2011). We assigned parcels within 13 mm of a centroid to the nearest subdivision. This was the smallest radius at which the vaIns and daIns parcels belonged to the Salience/Ventral Attention Network while the pIns parcels remained predominantly somatosensory.
3. **Atlas cross-check**: Informed by an approach employed by Wiglesworth et al. (2023), two of the current study’s authors independently compared the parcels chosen based on steps one and two with the Desikan et al. (2006) atlas to confirm anatomical overlap with the insula as defined in the latter. This led to the inclusion of further parcels identified as pIns.

We grouped vaIns and daIns parcels as anterior insula (aIns) and classified the remaining insular parcels as pIns. The final set comprised 21 insular parcels.

##### Feature selection (training set)

**MAD prefilter**. We calculated the median absolute deviation (MAD) of Fisher $z$-transformed functional connectivity (FC) across training participants for each insula-to-cortex edge (Xia et al., 2018). We retained edges at or above the 95th percentile of the MAD distribution and grouped them by target network (Pan et al., 2024; Wang et al., 2020).

**Regularized structural equation modelling**. As our main method of feature selection, we adopted the regSEM approach (Jacobucci et al., 2019). In anticipation of multicollinearity in the FC data, we employed elastic net regularization (eNET), which combines lasso and ridge penalties (Li et al., 2021; Marek et al., 2026). Predictor variables were standardized using training-set means and standard deviations. Regularization was implemented with $\alpha = .50$ and 30 values along the regularization path, with $\lambda$ selection based on the Bayesian Information Criterion (BIC). Penalization was confined to the regression parameters, and optimization was performed using coordinate descent. Bootstrap resampling was performed with replacement from the training set. Within each bootstrap sample, the regSEM was re-estimated and $\lambda$ selected via cv_regsem() from the ‘regsem’ package (Li et al., 2021).

#### Exploratory analyses

In the validation sample ($N = 201$), we correlated $g$ with each retained edge outside Control-A and Default-A using Spearman correlations and Benjamini–Hochberg (BH) correction within each pipeline. We compared daIns and vaIns edges using two-sided Wilcoxon rank-sum tests for absolute correlations ($|\rho|$) and two-sided Fisher’s exact tests for the proportions surviving BH correction.

We fitted ridge regression models to retained edges grouped by target network. We selected the penalty by cross-validation in the training sample and evaluated predictions of $g$ in the validation sample using Pearson $r$ and predictive $R^2$ (Table S9).

For graph analyses, we back-transformed Fisher $z$-values to Pearson $r$ and weighted edges by $|r|$. For each validation participant, we retained the strongest edges across the whole connectome at densities of 5%, 10%, 15%, 30%, 40% and 50%. For each insular parcel, we calculated the weighted participation coefficient (PC) as one minus the sum of squared network shares of its retained strength (Gordon et al., 2018; Khundrakpam et al., 2017). We correlated PC with $g$ using Spearman correlations and applied BH correction across 126 tests. For this exploratory analysis, we classified parcels with PC ≥ .62 and within-module degree $z \geq 2.5$ as connector hubs. For each parcel and network, we summed the retained absolute weights and divided this sum by the parcel’s total retained strength to obtain its proportional share. We correlated each measure with $g$ and applied BH correction separately to each set of 2,142 tests. For signed contrasts, we averaged Fisher $z$-values across all 7,959 insula-to-cortex edges by network and insular subdivision, excluding insula-to-insula edges. We correlated each participant’s aIns minus pIns contrast with $g$ using Spearman correlations and applied BH correction across 17 networks.

#### Task fMRI paradigm

Images from four stimulus categories (faces, places, tools, and body parts) were presented in separate blocks. Every image was displayed for 2 seconds, followed by a 500 ms inter-stimulus interval. Each block contained approximately two lure trials, in which stimuli were repeated at incorrect serial positions relative to the current *N*-back condition (Barch et al., 2013). These lure trials were included to ensure that participants were actively maintaining and updating information in memory (Barch et al., 2013; Bruton, 2024).

#### Table S1. Bifactor CFA fit indices

| Sample | $\chi^2$ ($df$) | CFI | TLI | RMSEA | SRMR |
| --- | --- | --- | --- | --- | --- |
| Training | 63.63 (22) | .959 | .932 | .058 | .037 |
| Validation | 22.64 (22) | .998 | .997 | .012 | .036 |

*Note.* Scaled chi-square statistics and robust CFI, TLI and RMSEA estimates are reported. Across both samples, the strongest loadings on $g$ were observed for fluid reasoning (PMAT) and crystallized ability measures (Picture Vocabulary and Oral Reading Recognition).

#### Table S2. Measurement invariance across samples

| Constraints | ΔCFI | $\Delta\chi^2$ ($\Delta df$) | $p$ |
| --- | --- | --- | --- |
| Factor loadings | .007 | 1.26 (10) | .9995 |
| Intercepts | −.003 | 8.41 (5) | .135 |
| Residual variances | −.001 | 10.05 (9) | .347 |

*Note.* Metric invariance was assessed by constraining general and domain-specific factor loadings to equality across samples. Within-factor equality constraints for the two-indicator factors were retained throughout. ΔCFI reflects changes in robust CFI. Scaled chi-square difference tests were computed using the Satorra–Bentler correction. Multi-group CFA supported configural, metric, scalar and strict invariance.

#### Table S3. MAD and CPM feature selection

| Measure | MAD | CPM |
| --- | --- | --- |
| Prefiltered edges | 398 | 212 |
| Shared proportion of prefiltered edges | 11.6% | 21.7% |
| Edges surviving regSEM | 30 | 45 |

The median absolute deviation (MAD) and connectome-based prediction modeling (CPM) pipelines shared 46 of 564 unique prefiltered edges (Jaccard similarity = .082).

#### Table S4. Enrichment of TNM-related connections (H1)

| Pipeline | Pathway | Base count | Selected | Enrichment | $p_{BH}$ |
| --- | --- | --- | --- | --- | --- |
| MAD | aIns–CEN | 288 | 4/30 | 3.68 | .0439 |
| MAD | aIns–DMN | 408 | 3/30 | 1.95 | .197 |
| CPM | aIns–CEN | 288 | 3/45 | 1.84 | .222 |
| CPM | aIns–DMN | 408 | 5/45 | 2.17 | .157 |

Of 7,959 edges, 288 linked aIns to the central executive network (CEN) and 408 to the default mode network (DMN). One-sided $p$-values before BH correction were .0219 and .1973 for MAD and .2219 and .0787 for CPM, respectively. BH correction was applied separately within each pipeline and insular division. No pIns–CEN or pIns–DMN edges survived MAD selection. CPM retained no pIns–CEN edges and two pIns–DMN edges (2/45, enrichment = 1.16, $p_{BH} = 1.00$).

### TNM-specific connectivity

#### Table S5. Sign prevalence and FC magnitude (H2)

| Pipeline / pathway | Edges | Predicted sign, % range (median) | Median of edge means ($r$) | Maximum $p_{BH}$ (sign) | Maximum $p_{BH}$ (magnitude) |
|---|---|---|---|---|---|
| MAD aIns–CEN | 4 | 85.3–96.7 (95.6) | .229 | $3.66 \times 10^{-68}$ | $3.40 \times 10^{-63}$ |
| MAD aIns–DMN | 3 | 75.2–97.5 (90.2) | −.183 | $8.47 \times 10^{-34}$ | $2.72 \times 10^{-40}$ |
| CPM aIns–CEN | 3 | 83.7–95.5 (87.0) | .125 | $1.55 \times 10^{-61}$ | $2.08 \times 10^{-53}$ |
| CPM aIns–DMN | 5 | 63.2–94.4 (76.8) | −.093 | $2.70 \times 10^{-10}$ | $4.38 \times 10^{-13}$ |

For each edge, we averaged Fisher $z$-values across training participants ($N = 552$), back-transformed the mean to Pearson $r$ and then calculated the median across edges in each category. Tests and effect sizes used Fisher $z$-values. BH correction was applied separately to sign and magnitude tests within each category. Wilcoxon effect sizes ($r = Z/\sqrt{N}$) for MAD ranged from .71 to .86 for three aIns–CEN edges (median .85) and from −.85 to −.56 for aIns–DMN edges (median −.80). The remaining MAD aIns–CEN edge yielded Cohen’s $d = 1.68$ in a one-sample $t$-test. CPM median Wilcoxon effect sizes were .72 for aIns–CEN and −.58 for aIns–DMN.

#### Table S6. Validation of TNM-specific FC–$g$ associations (H3)

| Pipeline | Insular parcel | Cortical parcel | $\rho$ | $p$ | $p_{BH}$ |
|---|---|---|---|---|---|
| MAD | Right daIns<br>RH_SalVentAttnB_Ins_2 | Right intraparietal sulcus<br>RH_ContA_IPS_2 | .1520 | .01561 | .02185 |
| MAD | Right daIns<br>RH_SalVentAttnB_Ins_2 | Right intraparietal sulcus<br>RH_ContA_IPS_3 | .2125 | .00123 | .00429 |
| MAD | Right daIns<br>RH_SalVentAttnB_Ins_2 | Right intraparietal sulcus<br>RH_ContA_IPS_4 | .2338 | .00042 | .00293 |
| MAD | Right daIns<br>RH_SalVentAttnB_Ins_2 | Left lateral PFC<br>LH_ContA_PFCl_2 | .0375 | .29843 | .34817 |
| MAD | Left vaIns<br>LH_SalVentAttnB_Ins_2 | Right inferior parietal lobule<br>RH_DefaultA_IPL_1 | −.0140 | .42170 | .42170 |
| MAD | Right daIns<br>RH_SalVentAttnB_Ins_2 | Left dorsal PFC<br>LH_DefaultA_PFCd_2 | −.1992 | .00229 | .00534 |
| MAD | Right daIns<br>RH_SalVentAttnB_Ins_2 | Left inferior parietal lobule<br>LH_DefaultA_IPL_1 | −.1578 | .01262 | .02185 |
| CPM | Right daIns<br>RH_SalVentAttnB_Ins_2 | Right intraparietal sulcus<br>RH_ContA_IPS_3 | .2125 | .00123 | .00981 |
| CPM | Left vaIns<br>LH_SalVentAttnB_Ins_2 | Right dorsal PFC<br>RH_ContA_PFCd_1 | .1014 | .07593 | .12148 |
| CPM | Left daIns<br>LH_SalVentAttnB_Ins_3 | Right dorsal PFC<br>RH_ContA_PFCd_1 | .0335 | .31841 | .37925 |
| CPM | Left daIns<br>LH_SalVentAttnA_Ins_3 | Left medial PFC<br>LH_DefaultA_PFCm_4 | −.0309 | .33184 | .37925 |
| CPM | Left vaIns<br>LH_SalVentAttnB_Ins_2 | Right medial PFC<br>RH_DefaultA_PFCm_2 | −.1131 | .05498 | .10997 |
| CPM | Left daIns<br>LH_SalVentAttnA_Ins_3 | Right medial PFC<br>RH_DefaultA_PFCm_2 | −.0175 | .40246 | .40246 |
| CPM | Left daIns<br>LH_SalVentAttnB_Ins_3 | Left ventromedial PFC<br>LH_DefaultA_PFCm_1 | −.1584 | .01236 | .04946 |
| CPM | Left vaIns<br>LH_SalVentAttnB_Ins_2 | Left precuneus / PCC<br>LH_DefaultA_pCunPCC_1 | −.1355 | .02759 | .07358 |

Rows follow Fig. 3. Schaefer-400 parcel names omit the common 17Networks_ prefix. LH and RH denote hemisphere. ContA denotes CEN and DefaultA denotes DMN. PFC = prefrontal cortex, PCC = posterior cingulate cortex. Spearman $\rho$ relates FC to cognition-only $g$ in validation ($N = 201$). One-sided $p$-values were BH-corrected across seven MAD or eight CPM edges. Five MAD and two CPM edges survived correction, including the right daIns–IPS_3 edge in both pipelines.

### Exploratory analysis of functional connectivity

#### Table S7. Exploratory non-TNM connections

| Measure | MAD | CPM |
| --- | --- | --- |
| Selected / BH-significant edges | 23 / 7 | 35 / 15 |
| Significant $\rho$ range | −.266 to .252 | −.239 to .261 |
| BH-significant edges by network | Control (3), DAN (3), Salience/Ventral Attention (1) | Control (7), DAN (3), Default (2), Somatomotor (2), Limbic (1) |

Across the main and exploratory MAD analyses, all 11 Control edges correlated positively with $g$ and four of five Default edges correlated negatively (15/16 in the predicted direction, 93.8%). Among CPM edges (exploratory), four of five Control-C edges showed positive associations, whereas four of five Control-B edges and both Default-B edges showed negative associations.

Four of seven significant MAD edges (exploratory) and seven of 15 significant CPM edges (exploratory) involved parietal parcels, the majority of which were positive.

#### Table S8. Insular subdivision comparisons

| Pipeline and measure | daIns | vaIns | pIns |
| --- | --- | --- | --- |
| MAD selected, $n$ (%) | 19 (82.6) | 3 (13.0) | 1 (4.3) |
| MAD significant, $n$ (%) | 4 (57.1) | 3 (42.9) | 0 (0.0) |
| MAD mean $\lvert\rho\rvert$ | .106 | .226 | .029 |
| CPM selected, $n$ (%) | 22 (62.9) | 7 (20.0) | 6 (17.1) |
| CPM significant, $n$ (%) | 9 (60.0) | 5 (33.3) | 1 (6.7) |
| CPM mean $\lvert\rho\rvert$ | .127 | .173 | .097 |

Percentages describe the composition of each row. Within subdivisions, 4/19 daIns and 3/3 vaIns edges survived BH correction for MAD (Fisher’s exact $p = .023$), compared with 9/22 and 5/7 for CPM ($p = .215$). Wilcoxon rank-sum tests comparing $|\rho|$ yielded $W = 4$ ($p = .014$) for MAD and $W = 50$ ($p = .181$) for CPM.

#### Table S9. Network-specific prediction of $g$

| Pipeline | Target network | Edges | Pearson $r$ | Predictive $R^2$ |
| --- | --- | --- | --- | --- |
| MAD | Control–C | 2 | .301 | .061 |
| MAD | Default–A | 3 | .255 | .057 |
| MAD | DAN–B | 5 | .271 | .056 |
| MAD | Control–A | 4 | .239 | .052 |
| MAD | Default–B | 2 | .204 | .034 |
| MAD | Salience/Ventral Attention–A | 3 | .138 | .019 |
| MAD | Control–B | 5 | .130 | .015 |
| MAD | DAN–A | 2 | .070 | .004 |
| MAD | Salience/Ventral Attention–B | 3 | .186 | .002 |
| CPM | Control–C | 5 | .302 | .087 |
| CPM | DAN–B | 6 | .295 | .083 |
| CPM | Control–B | 5 | .269 | .072 |
| CPM | Default–B | 2 | .262 | .067 |
| CPM | Somatomotor–A | 2 | .246 | .044 |
| CPM | Control–A | 3 | .216 | .036 |
| CPM | Salience/Ventral Attention–A | 3 | .207 | .033 |
| CPM | Default–A | 7 | .187 | .032 |
| CPM | Limbic–B | 5 | .146 | .004 |
| CPM | DAN–A | 6 | .140 | −.017 |

DAN = dorsal attention network. Pearson $r$ relates predicted and observed $g$. Predictive $R^2$ equals one minus the sum of squared prediction errors divided by the sum of squared deviations from the validation mean. Negative $R^2$ indicates larger squared error than prediction using that mean. Single-edge sets (MAD Somatomotor-B and CPM Salience/Ventral Attention-B) had no model estimates.

### Supplementary results: graph-theoretical analyses

#### Table S10. Insular participation coefficients (PC) and *g*

Mean PC increased and its variability decreased with increasing graph density. Connector hubs were rare, with prevalence generally declining at higher densities. Of 126 parcel-density correlations, 114 (90.5%) were negative and 18 survived BH correction. Sixteen of the 21 insula parcels showed negative associations at all six density thresholds.

| Parcel | $\rho$ at 30% | $\rho$ at 40% | $\rho$ at 50% |
| --- | --- | --- | --- |
| Left daIns | −.248 | −.237 | −.233 |
| Right pIns | −.221 | −.233 | −.238 |

The left daIns association at 30% density had $p < .001$ and $p_{BH} = .022$. The right pIns associations were significant at all three densities shown. BH correction covered all 126 tests.

#### Table S11. Proportional insula-to-network connectivity

| Target network | Mean $\rho$ | Direction and count | BH-significant |
| --- | --- | --- | --- |
| Control-A | .089 | 104/126 positive | 8 |
| Default-A | −.082 | 108/126 negative | 2 |
| Default-B | −.088 | 100/126 negative | 5 |
| Default-C | −.102 | 118/126 negative | 4 |
| Limbic-A | −.149 | 122/126 negative | 19 |
| Limbic-B | −.120 | 116/126 negative | 7 |

BH correction was applied across all 2,142 parcel-network-density combinations.

#### Table S12. Absolute insula-to-network connectivity strength

| Network | Association with *g* |
| --- | --- |
| Control-A | Mean $\rho = .036$ for absolute strength and .089 for proportional strength. |
| Default subdivisions | Absolute strength showed negative associations with *g*. |
| Limbic subdivisions | Absolute strength showed negative associations with *g*. |

Four of 2,142 absolute-strength associations survived global BH correction. Absolute strength is the sum of retained $|r|$ values linking a parcel to a network, before division by the parcel’s total strength.

#### Table S13. Signed aIns–pIns connectivity contrasts

| Target network | $\rho$ | $p_{BH}$ |
| --- | --- | --- |
| Control-C | .262 | .001 |
| Default-B | −.202 | .013 |

For each network, we subtracted mean signed pIns connectivity from mean signed aIns connectivity on the Fisher *z*-scale. Positive $\rho$ indicates a larger aIns–pIns difference at higher *g*. Negative $\rho$ indicates a smaller difference. The contrast alone does not establish the sign of either subdivision’s connectivity. BH correction covered all 17 networks.
